# Multinucleated cells resist crowding in an epithelial tissue

**DOI:** 10.64898/2026.12.15.774217

**Authors:** Caroline M. Barotta, Mason A. Miguel, Bennett C. Sessa, Antonio Santos-Peral, Tijana Ivanovic, Hannah G. Yevick

## Abstract

While most cells in the body are mononucleate, cells can fuse together to form large, multinucleate cells called syncytia. In an epithelium, these syncytia can be advantageous, for example driving wound-healing, or pathological, forming from viral infections like SARS-CoV-2. Advantageous syncytia are retained in the tissue as they perform their function while tissue health improves with the extrusion of pathological syncytia. What physically determines how effectively a syncytium maintains its presence within a cell population is unknown. We harness a tunable co-culture syncytial system where MDCK cells modified with the viral fusogen protein hemagglutinin can fuse on demand to create syncytia of varying sizes inside a mononucleate MDCK tissue background. The mononucleate cells proliferate, increasing cell crowding over time. We demonstrate that syncytia resist crowding better than mononucleate cells. We identify that large-scale structural reorganization occurs inside the syncytia post-fusion, with cells forming supracellular structures that are much larger than a single mononucleate cell: nuclei are drawn together to form central rings, and the microtubule and actin cytoskeleton form long radial arrays. These supracellular structures persist in syncytia as they maintain their cross-sectional area in the increasingly dense environment. Our results impact our understanding of how syncytia of all types are able to coexist inside a tissue by illustrating how syncytial size, nuclear arrangement, and cytoskeletal positioning inform a syncytium’s mechanical stability.

## Introduction

In many biological contexts, mononucleate cells fuse their plasma membranes to form larger, multinucleated cells known as syncytia (1). Fusion-formed syncytia play an important role in organogenesis (2, 3), improve large-scale coordination in muscle cells (4), and function as barriers as in the syncytiotrophoblast within the placenta (5). However, syncytia can also be pathological, induced by wounds (6–8), aging (9), or rejection of implanted biomaterials (10).

Syncytia often coexist *in vivo* among healthy epithelial cells. For example, in certain viral infections, including HSV (11), RSV (12), and SARS-CoV-2 (13), syncytia are formed in infected tissue and persist over long periods of time (14). It is advantageous for the health of the tissue to extrude infected cells (15–17). To avoid removal from an epithelium, these cells must be able to withstand cell density-dependent stresses that increase over time with cell proliferation. In healthy mononucleate tissues, cells respond to cell crowding by a reduction in cellular cross-sectional area (18–20), changes in nuclear position and YAP localization (21, 22), and regulation of cell extrusion (23); changes in cell shape and dynamics in epithelial layers in response to density have also been extensively modeled (24–26). In contrast, while the mechanisms that form syncytia have been well studied (27, 28), it is unknown how syncytia, once present, respond to stresses associated with proliferation in a mononucleate tissue. How are syncytia able to remain in a population of cells that differ substantially in size and mechanical properties? An understanding of what allows syncytia to persist in a tissue will deliver new ways to interpret and selectively remove unwanted syncytia, such as those that are the outcome of infection.

To investigate the response of syncytia to cell density-dependent pressure, we modify MDCK epithelial cells to express a viral fusogen that can be triggered to induce syncytialization. We co-culture two populations within a single monolayer: wild-type mononucleate MDCK and fused MDCK syncytia. In response to increasing cell density, all cells reduce their cross-sectional area, but we find that mononucleate area proportionally decreases the most. Syncytia are therefore better able to resist compression, with smaller syncytia (*r <* 30 µm) resisting compression best. We demonstrate that within 24 hours post-fusion syncytia undergo large-scale reorganization of their cellular components into novel supracellular structures: nuclei rearrange into dense rings and the cytoskeleton forms long, radial networks. These nuclear and filamentous supracellular structures correlate with how syncytia maintain their size and shape. These results uncover how size and structure could inform the robustness of diverse types of *in vivo* syncytia.

## Results

To create syncytia of tunable size, we generated an MDCK cell line that stably expresses the fusogen protein hemagglutinin (HA) derived from Aichi/X31-type influenza (referred to as MDCK-HA+). We mixed these cells with the same MDCK cell line without the viral fusogen modification (referred to as MDCK-WT); these cells lack the ability to fuse on their own and act as typical MDCK cells. We seeded this coculture at low densities on tissue culture dishes and allowed the cells to grow to confluence over 48 hours. Once the cells were confluent, we exposed the monolayer to a low pH, which triggered a conformational change in the HA, allowing cells to fuse together (see Materials and Methods for further details). The HA+ cells can fuse with both other HA+ cells and WT cells around them. By culturing at 4% MDCK-HA+ and 96% MDCK-WT, we created syncytia that are sparsely distributed throughout the dish and surrounded by unfused mononucleate cells (Fig 1a). The size and shape of the syncytia are determined by the cellular number and location of the MDCK-HA+ islands and the number of surrounding WT cells that are additionally fused with MDCK-HA+ neighbors, which may also depend on the fusogen expression level of the particular MDCK-HA+ cells and the local cellular density. Because of this stochasticity, the resulting syncytia spanned a wide range of sizes, from 2 nuclei (*r ∼* 10 µm) to 150 nuclei (*r ∼* 120 µm).

**Fig 1.**
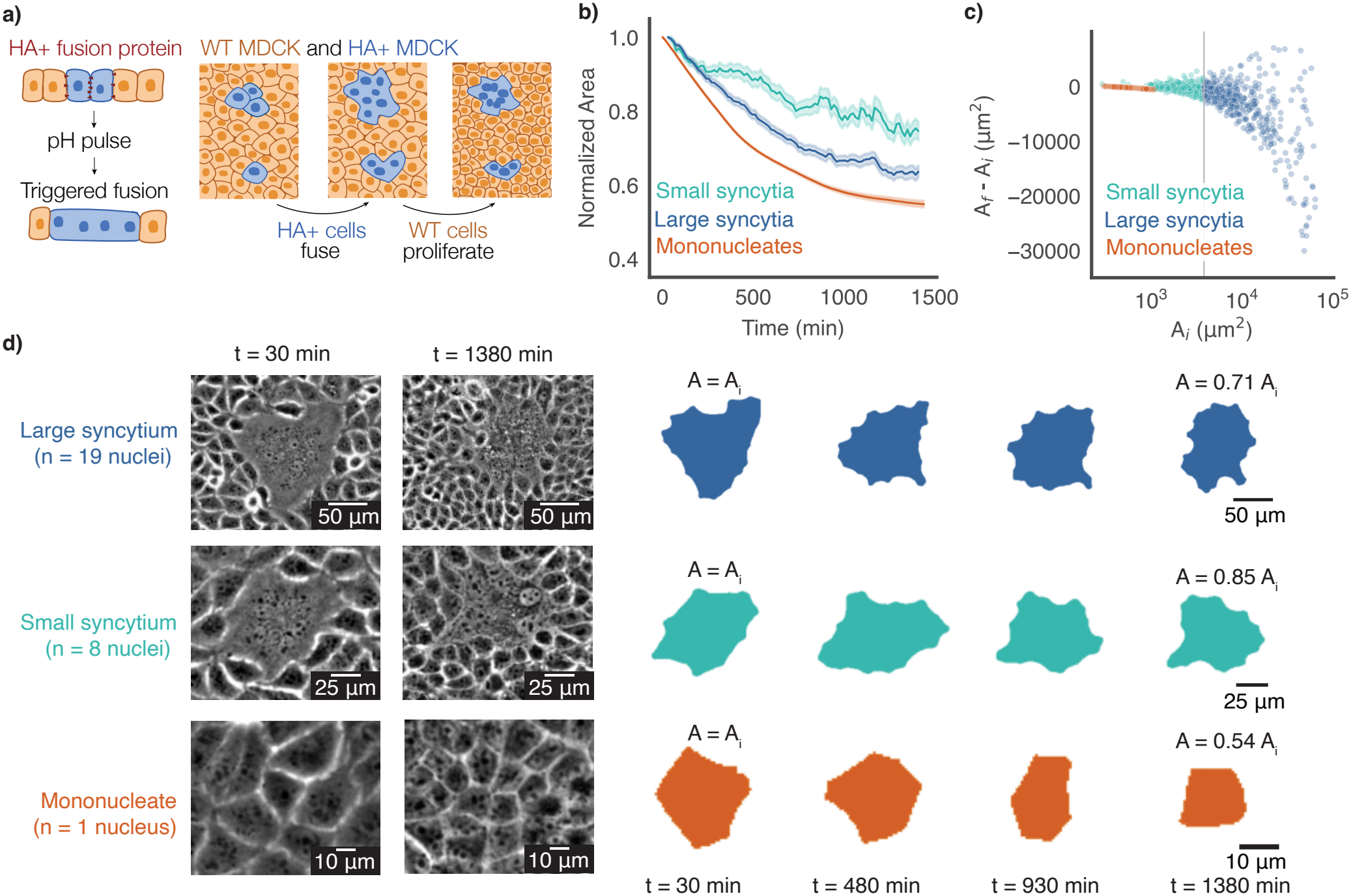
Cross-sectional area change of syncytia (a) Co-cultures of mononucleate MDCK cells and multinucleated syncytia are created by mixing WT MDCK cells (orange) with HA+ modified cells (blue). HA+ modified cells fuse with each other and with neighbors in response to a low pH pulse, creating syncytia. After fusion, mononucleate cells proliferate, increasing the density of the tissue over time. (b) Average change in normalized area over time; shaded regions represent standard error of the mean. As cell number increases over time, the normalized average cross-sectional area of all the populations decreases. Small syncytia (*A*_*i*_*<* 3800 µm^2^, teal) have the smallest decrease in area, followed by large syncytia (*A*_*i*_ *>* 3800 µm^2^, blue) and mononucleate cells (orange), respectively. (c) Unnormalized area change as a function of initial size shows size dependence on area change, with the smallest syncytia shrinking the least. (d) Phase contrast images of syncytia near the beginning (*t* = 30 min) and end of experiment (*t* = 1380 min). Identified boundaries of the cells are shown over time. Boundaries are normalized to same initial size.

We recorded time-lapse phase contrast microscopy images of the syncytia and mononucleates for 24 hours, recording videos of 1,039 syncytia and 525,668 mononucleates. The difference in population size resulted from the sparse seeding of HA+ modified cells relative to MDCK-WT. Mononucleate cells were healthy and continue to proliferate, while we observed that MDCK syncytia could not successfully divide and proliferate (Supplemental Movie S1). Over the course of those 24 hours, the unfused mononucleate cells had on average one cell cycle within the observation time, leading the initially confluent tissue to become more dense over time (SI Fig S1). In contrast, syncytia very rarely attempted to but failed to divide.

### Syncytia maintain size

To investigate if syncytial cells respond uniquely to increasing tissue pressure we tracked the size and shape of both the mononucleate cells and syncytia within the field of view (Materials and Methods and Movie S1). To explore the impact of initial cross sectional area we defined two populations of syncytia: small syncytia (*A*_*i*_ *<* 3800 µm^2^, where *A*_*i*_ is the initial area of the syncytia), which have a median nuclear number of *n* = 6 nuclei, and large syncytia (3800 *< A*_i_ *<* 63400 µm^2^) which have a median nuclear number *n* = 22 nuclei. Small syncytia have a smaller range of size, but large syncytia span orders of magnitude of size (SI Fig S2).

As tissue density increases, mononucleate cells shrank over 24 hours to on average 54.8 ± 0.9% of their initial average area, shown as the decrease in normalized area in Fig 1b, consistent with previous studies of MDCK cells in a proliferating tissue (18–20). In contrast to under-confluent MDCK tissues where the division process is preceded by growth of the mother cell, MDCK cells within a mature epithelium have been found to undergo volume reducing divisions and density-dependent cell cycle arrest, leading to a globally shrinking average size across the population (20).

In contrast, we found that syncytia shrank less than the mononucleate cell population. Small syncytia best maintained their cross-sectional area, shrinking to an average 74.6 ± 2.5% of their initial area, while large syncytia shrank to an average 63.6 ± 1.7% of their initial area (Fig 1b and 1d). We also considered the total area change of the cells as a function of their initial size (Fig 1c), and found that the largest syncytia had the largest change in absolute size, while the small syncytia had the smallest.

### Nuclei aggregate within syncytia

To determine what might be allowing syncytia to resist crowding we investigated how nuclei are positioned in the cells. In mononucleate cells, the nucleus – the largest and stiffest organelle – is largely responsible for cross-sectional area maintenance; in crowded tissues, an epithelial cell’s cross-sectional area approaches the size of its nucleus while becoming elongated in the z direction (21, 29). We hypothesized that nuclei also played an important role in area maintenance for multinucleated syncytia.

We labeled the nuclei with 100 ng/mL Hoechst 33342 to track their dynamics. We found that over 24 hours, syncytia undergo large-scale rearrangement of their nuclei as the nuclei aggregate towards the center of the cell (Fig 2a). In large syncytia, these aggregates formed densely packed rings with overlapping nuclei (Movie S2, SI Fig S3). The cell at the center of these rings maintained a tall height profile (*∼* 6-8 µm) (Fig 2b); the cell height outside the nuclear ring, in comparison, was much thinner (*∼* 1-2 µm).

**Fig 2.**
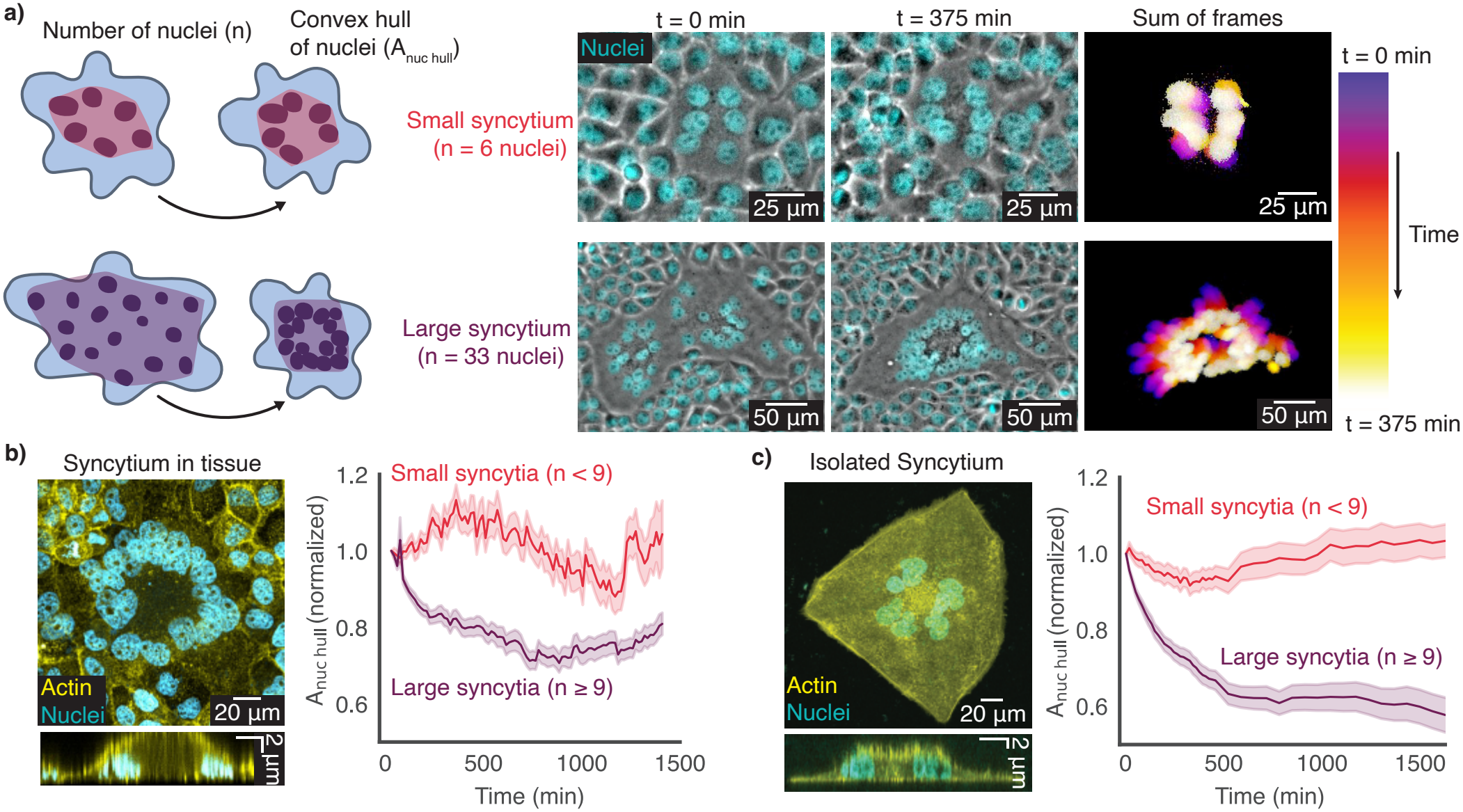
Nuclear aggregation in syncytia (a) Nuclear hull area is defined as the area of the convex hull of nuclear fluorescence, *A*_nuc hull_, shown in red for small syncytia and purple for large syncytia in schematic. In syncytia, nuclei aggregate to center of cell over time. Sum of frames showing nuclear fluorescence within boundary of syncytia is colored by time and shows trajectory of nuclei during aggregation (far right). In small syncytia, aggregation is small; in large syncytia, aggregation causes directed, large-scale motion of nuclei to central ring. (b) Immunofluorescent image of nuclear aggregate and z-slice profile taken across diagonal of cell (left). Average *A*_nuc hull_ over time in proliferating tissue (right); shaded regions represent standard error of the mean. Small syncytia (red) have a small change in normalized nuclear hull area *A*_nuc hull_, while large syncytia (purple) show larger decrease. (c) Similar behavior of nuclear aggregation is observed in isolated syncytia.

To address how fast the aggregation of nuclei happens, we quantified the change in nuclear positioning by calculating the area of the convex hull that surrounds all nuclei within the identified syncytial boundaries, *A*_nuc hull_, normalized by the initial convex area (Fig 2b). For small syncytia, this value fluctuated about 1 but did not steadily increase or decrease. This reflects the fact that small syncytia have nuclei that initialize post-fusion close to the center of the cell; while they are not stationary, they do not move across large distances. In large syncytia, however, we observed directed motion of the nuclei from their initial positions towards the center. This resulted in a decrease in the nuclear hull area over time until the ring was formed. We confirmed that similar structural rearrangements occurred in syncytia without neighboring cells (Fig 2c), indicating that these large nuclear structures are not forming solely in response to proliferation density stresses. To compare between isolated syncytia and syncytia in tissue, which may initialize at different sizes, we defined small syncytia as having nuclear number *n ≤* 9 and large syncytia as having nuclear number *n >* 9, based on the distributions of nuclear numbers for the two size populations in tissue (SI Fig S4).

### Nuclear reorganization accompanies area change

To determine if a link exists between the nuclear structure formed in syncytia and the cell area, we calculated both the overall change in cell area (Δ*A*) and the change in nuclear hull area (Δ*A*_nuc hull_) for cells of a given size (Fig 3a). The change in nuclear hull area as a function of size closely matched the change in overall cell area over time (Fig 3a). The smallest syncytia had the smallest absolute change in their nuclear hull area and the smallest change in their total area; the largest syncytia had the largest absolute change in both. The Pearson’s correlation coefficient between Δ*A* and Δ*A*_nuc hull_ for all the syncytia is *r* = 0.76 ± 0.05, indicating a positive linear correlation (SI Fig S5).

**Fig 3.**
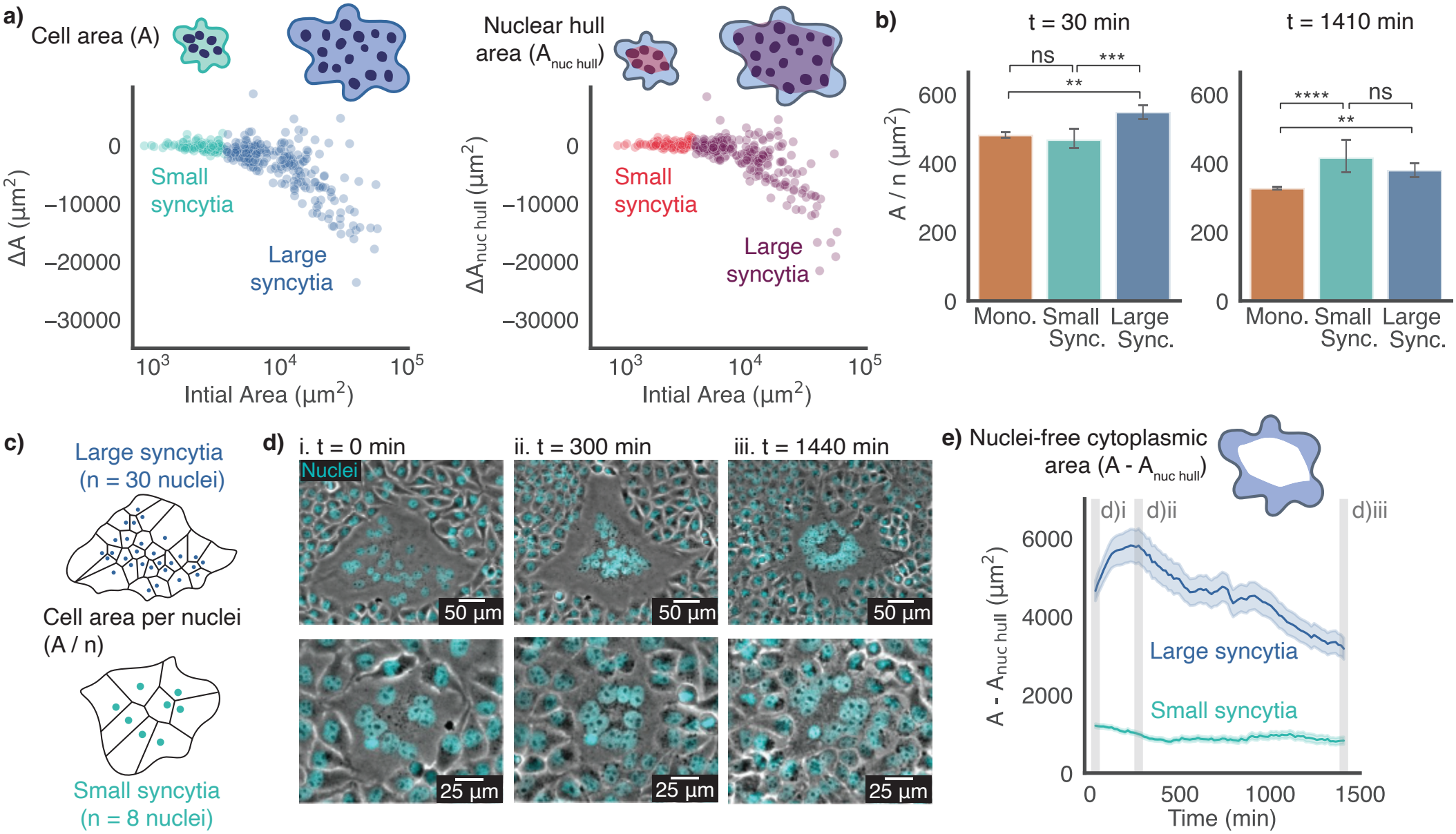
Nuclear dynamics track with area change (a) Change in cell area as a function of size (left) follows similar trend as change in nuclear hull area (right). The smallest syncytia, which have the smallest change in cross-sectional cell area, have the smallest change in nuclear hull area. Large syncytia, which have a larger cell area decrease, also have a large nuclear hull area decrease. (b) Area per nuclei (*A/n*) of cell populations at beginning (left) and end (right). Small syncytia and mononucleates initially have similar *A/n* measurements. At long times, however, both large and small syncytia have similar *A/n* values, larger than the average mononucleate value. Significance was calculated using an independent T-test; *p >* 0.05 is marked ns, *p <* 0.05 is marked *, *p <* 0.01 is marked **, *p <* 0.001 is marked ***, and *p <* 0.0001 is marked ****. (c) *A/n* is equivalent to the average size of Voronoi tessellations about nuclei. (d) Phase contrast images of large syncytia (top) and small syncytia (bottom) with labeled nuclei (cyan). Cell size does not fully collapse to nuclear hull during nuclear aggregation, indicated by the nuclei-free cytoplasm around the nuclear ring. (e) Average nuclei-free cytoplasmic area (*A − A*_nuc hull_) over time; shaded regions represent standard error of the mean. The cytoplasmic area not covered by the nuclear hull does not go to 0 for either small syncytia (teal) or large syncytia (blue). In large syncytia, this value first increases as nuclei aggregate, leaving large amounts of nuclei-free cytoplasm.

Dividing cell area by nuclear number (*A/n*) allowed us to isolate on average how much cross-sectional area was associated with each nucleus (Fig 3b); this is equivalent to the average size of a Voronoi tessellation around each nucleus (Fig 3c). Initially, small syncytial nuclei maintained on average the same amount of area as the single nucleus in mononucleate cells: 469 ± 157 µm^2^ for small syncytia and 482 ± 40 µm^2^ for mononucleate cells. While large syncytia initialized with a significantly larger amount of cytoplasmic area per nucleus (549 ± 172 µm^2^), by long time periods, small and large syncytia maintained statistically equivalent area per nucleus. Mononucleate cells, however, had a significantly lower cross-sectional area per nucleus (328 ± 27 µm^2^) than both small (417 ± 161 µm^2^) and large (380 ±133 µm^2^) syncytia. The changes in these values reflect how well the populations are maintaining cross-sectional area over time: small syncytia had the smallest change in *A/n* over time, followed by large syncytia, and finally mononucleate cells (SI Fig S6).

### Syncytia maintain cellular area outside the central nuclear aggregate

To address if the nuclear hull is responsible for maintaining the entire cell area, we considered the amount of cellular area that is not covered by the nuclear hull, calculated by *A − A*_nuc hull_ (Fig 3d and e). If nuclei were the only structures maintaining cell area, we would expect that cell area would immediately collapse onto the area of the nuclear hull as the nuclei aggregate, and the value *A − A*_nuc hull_ would approach 0. However, this was not true for either population of syncytia. Even at long times, both small and large syncytia had area not covered by the nuclear hull: an average of 25 ± 2% of their area for large syncytia and 32 ± 3%for small syncytia. In contrast, the cross-sectional area outside the nucleus for mononucleate cells was 59 ± 1% of their area at the end of the experiment.

The dynamics of the size and shape change therefore do not continuously track with nuclear dynamics. In large syncytia in particular, nuclear aggregation typically happened faster than area shrinking (Fig 3d and Fig 3e). While small syncytia showed a decrease in *A − A*_nuc hull_, large syncytia showed a non-monotonic behavior. *A − A*_nuc hull_ first increases over time, as the nuclei aggregate to the clump and leave a larger amount of cytoplasm without nuclear coverage. After aggregation, the area decreases over time, as the nuclei-free cytoplasm slowly shrinks in response to the increasing pressure in the tissue.

### Syncytia maintain excess perimeter

To isolate more quantitatively how the cellular area outside the central nuclear aggregate evolves, we considered the cell contour’s perimeter and curvature over time. In mononucleate cell tissues, cell-density driven compression in area is accompanied by a decrease in excess perimeter of the cells (25). We hypothesized that if syncytia were in an increasingly dense environment they would also decrease its perimeter and become more round, similar to shape of the nuclear clump. We identified, however, that in contrast to mononucleate cells, syncytia under compression have increased protrusions that persist even as the cell is becoming smaller (Fig 4a).

**Fig 4.**
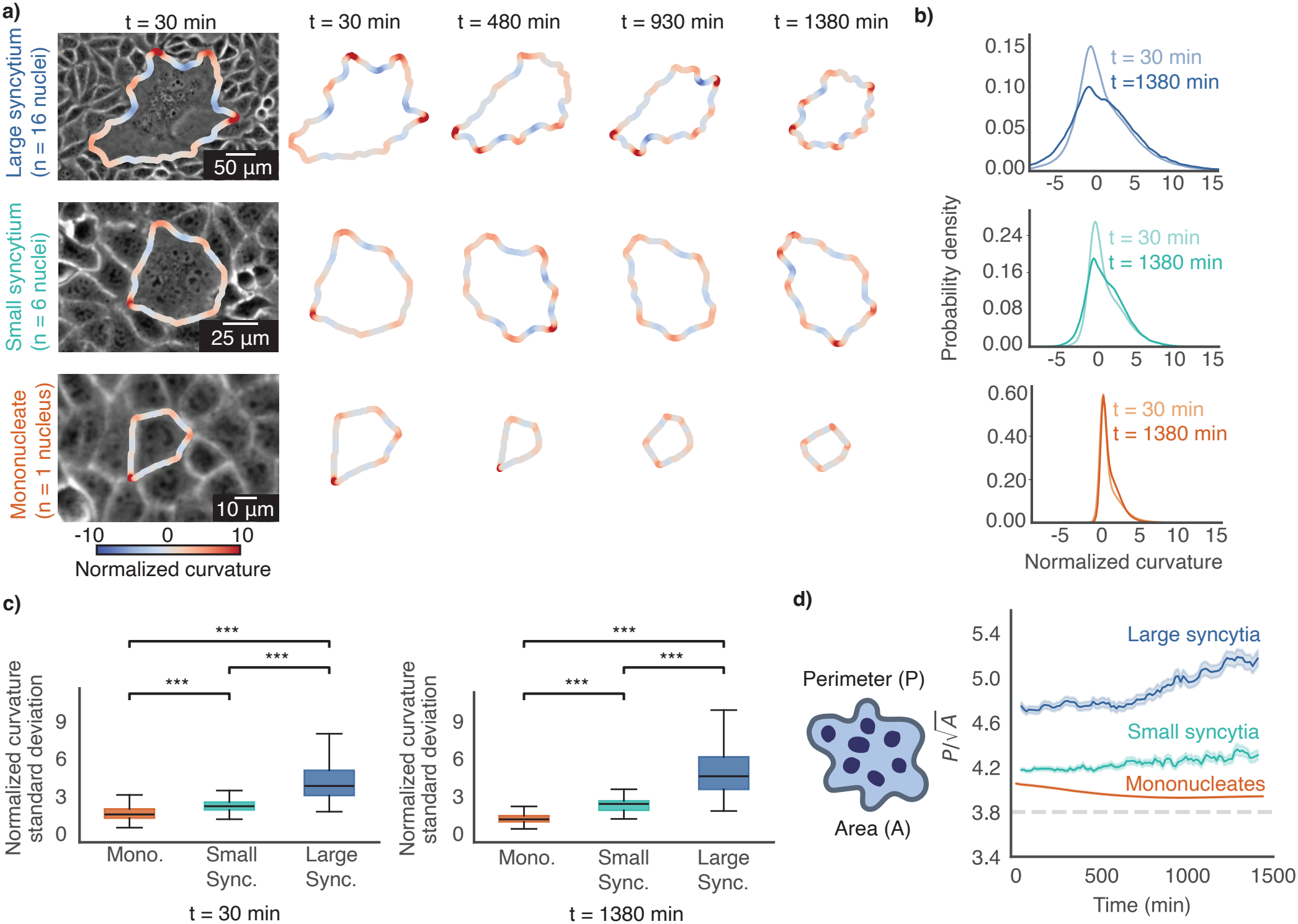
Syncytia maintain high curvature (A) Perimeter of syncytia show increased protrusions of sharp positive (red) curvature and negative (blue) curvature. Increased curvature remains even as the perimeters fluctuate and the cells shrink. (b) Distributions of normalized curvature *z* = *κP/*(2*π*) for large (blue), small (teal), and mononucleate (orange) cells at beginning and end of experiment. Largest syncytia have the broadest distribution of normalized curvature, followed by small syncytia, and mononucleate cells. (c) Large syncytia have the largest standard deviation of their normalized curvature distribution; this increase curvature remains over the course of the experiment. Significance was calculated using two-sided Welch’s T-tests, with Holm correction applied across the three population pairs at two time points. Boxes show the median and interquartile range (IQR); whiskers extend to the most extreme observations within 1.5 IQR of the quartiles. *p <* 0.001 is marked with ***. (d) Mean excess perimeter, quantified by shape parameter 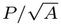 over time; shaded regions represent standard error of the mean. The shape parameter decreases for mononucleate cells as the tissue gets denser, approaching the transition between solid and liquid, estimate for a self-propelled Voronoi model to be 3.8 (dashed gray line). Both small and large syncytia have increased shape parameters; shape parameter for large syncytia increases over time.

For each cell population, we calculated size-normalized curvature *z* = *κP/*(2*π*), where *κ* is the unnormalized curvature and *P* is the perimeter of the cell (see Materials and Methods); the normalization allowed us to compare curvatures across populations with different typical radii. For mononucleate cells, a peak in the distribution of size-normalized curvature near 0 indicate that most of the cell perimeter is low-curvature, while a tail in the positive indicates high positive-curvature corners (Fig 4a,b). Syncytia also exhibited protrusive regions of high curvature, but with larger tails into both positive and negative curvature, with the large syncytia being the most protrusive. While the shape of each individual cell changed over time, the distributions of curvature in both syncytia and mononucleate cells were largely unchanged between the beginning and end of the experiment, indicating that regions of high or low curvature were not selectively compressed (Fig 4b). For any simple closed curve, the arclength-weighted mean of *z* is exactly 1; because the mean of *z* carries no meaningful information, we consider the width of the distributions by calculating the per-cell standard deviation (Fig 4c). At both the beginning and end of the observation period, the standard deviation of normalized curvature is highest in large syncytia, followed by small syncytia and mononucleates.

We then asked how the protrusive boundary evolved relative to the syncytial area. We calculated the shape parameter 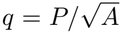, which characterizes the excess perimeter for the shapes (Fig 4d). The shape parameter is bounded by *q* = 3.54 for a circle; in a confluent self-propelled Voronoi model, the mean shape parameter is approximately 3.8 in the solid phase, and larger in the liquid phase (25). Initially, the mononucleate cells had a shape parameter of 4.054 ± 0.005, as the tissue was barely confluent and the cells were not compacted. Large syncytia had the largest initial shape parameter at 4.75 ± 0.03, while small syncytia had an initial shape parameter of 4.18 ± 0.01. Syncytia initialized with a larger excess perimeter than mononucleate cells because the random seeding and subsequent proliferation and fusion of MDCK HA+ cells can lead to a rough initial contours, particularly for large syncytia that are comprised of 10 or more cells. As the tissue became more dense and the cells become more compacted, the shape parameter for mononucleate cells approached 3.940 ± 0.002, similar to results found by Devany et al (19). In contrast, the shape parameter of both small and large syncytia increased to 4.31 ± 0.04 and 5.17 ± 0.07 respectively, indicating syncytia did not lose excess perimeter even as their area decreased.

### Cytoskeleton reorganizes into supracellular-sized structures in syncytia

To establish what structures extend beyond the nuclei into the syncytial periphery, we imaged the localization of cytoskeletal proteins in the cells. We fixed slides 1 hour after fusion and 20 hours after fusion, and labeled the microtubule (MT) network and filamentous actin (F-actin) (see Materials and Methods). We found that the microtubules in syncytia developed a large network radiating from the nuclear cluster in the center of the cell (Fig 5a). In small syncytia, this network developed rapidly; we saw strong radial alignment at both 1 hour and 20 hours after fusion. In larger syncytia, however, the microtubule network was initially random. By 20 hours, it had coalesced about the center of the nuclear clump and developed extended radial fiber stretching radially out from the cluster to the edge of the cell. These fibers can be as long as 50 µm in length, about 5 times the length of an average mononucleate cell radius at the same time point.

**Fig 5.**
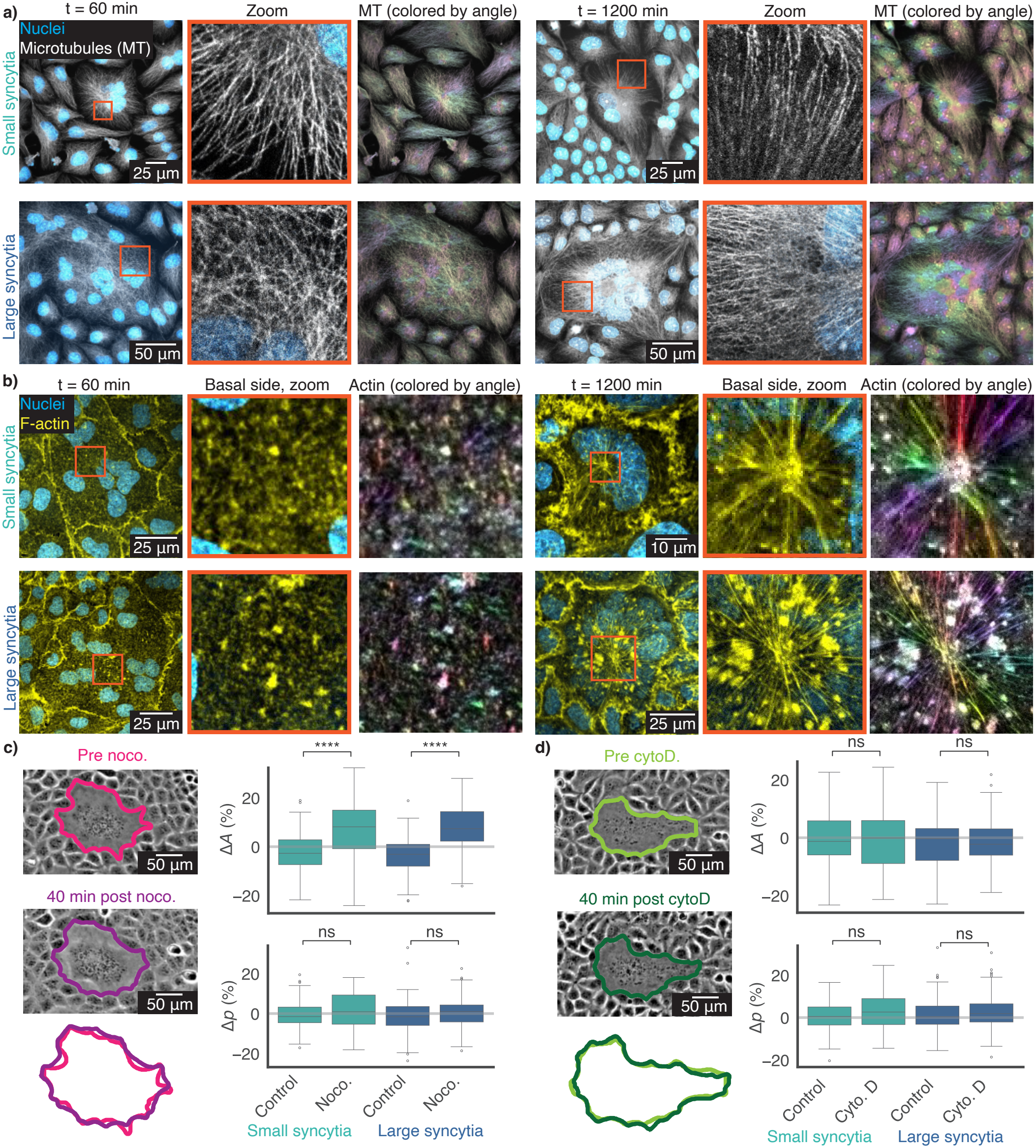
Cytoskeleton of syncytia rearranges post-fusion (a) Immunofluorescence of microtubule network shows radial alignment of long microtubule fibers, which develop quickly in small syncytia but appear in large syncytia by 20 hours. (b) Immunofluorescence of filamentous actin (F-actin) shows development of increased actin in center of syncytia and radial fibers on the basal side of syncytia by 20 hours. (c) Inhibition of microtubule network with nocodazole causes an increase in the size of syncytia, but no change in perimeter, as syncytia expand outward. Box plots show median and IQR; whiskers extend to 1.5 IQR. Significance was calculated using an independent T-test; *p >* 0.05 is marked ns and *p <* 0.0001 is marked ****. (d) Inhibition of F-actin with Cytochalasin D. causes no significant change in either syncytial area or perimeter.

In cells fixed 20 hours after fusion, we saw large scale reorganization of F actin. At the basal side of syncytia, we saw increased intensity of actin in the center of the nuclear aggregate. Additionally, we observed basal radial actin stress fibers distributing around the nuclear clump, particularly in larger syncytia (Fig 5b). These fibers spanned between 5 - 30 µm in length, 0.5 - 3 times as long as an average mononucleate cell radius at the same time point.

We turned to targeted drug inhibitions to isolate the effects of these large-scale cytoskeletal structures on area maintenance (Movie S3). First we inhibited microtubules with 5 uM nocodazole. Next we inhibited F-actin with 0.5 uM Cytochalasin D (CytoD). Immunofluorescence confirmed that this amount of exposure was sufficient to depolymerize all microtubules and filamentous actin in both small and large syncytia (SI Fig S7).

At long times, the inhibitors acted on not just the cytoskeleton but also on the surrounding tissue density and mechanics. For example, mononucleate cell division is inhibited by both nocodazole and CytoD. The inhibitors also decrease the number of mononucleates in the tissue, because cells that round up and begin to divide cannot reenter the tissue. This causes a decrease in cell number and thus pressure in the tissue (SI Fig S8). In order to minimize effects from changing density of cells, we considered the size and shape index of cells immediately before and 40 minutes after the inhibitors are added.

MT inhibition led to an increase in syncytial area for both small and large syncytia, but had no effect on syncytial perimeter (Fig 5c). Incorporating these two measures together indicates a decrease in shape index, as the cells became more round and lost some protrusions as they get larger. In contrast, actin polymerization inhibition did not lead to a significant change in area or perimeter of syncytia (Fig 5d). We found that while MT inhibition did not significantly affect the area or perimeter of mononucleate cells (Δ*A*, Δ*p ≈* 0) within the time considered, actin polymerization inhibition caused mononucleate cells to decrease in area and perimeter (Δ*A*, Δ*p* are negative) as the cells shrank and rounded up (SI Fig S8), making the lack of shape or size change in syncytia in the case of CytoD treatment more striking.

## Discussion

### Novel supracellular structures form upon removal of cell-cell junctions

We demonstrate that MDCK syncytia are better able to withstand compressive pressure from increasing cell density than mononucleate MDCK cells. This result may be surprising if we only consider the role cell-cell junctions play in a cell’s mechanical profile. Previous work has found that cells with reduced cell-cell junction strength are more easily compressed, and lose mechanical cell competition due to their decreased ability to transmit forces away from the cell interface (30, 31). With no cell-cell junctions within their large cross-sectional area, how are syncytia able to resist compressive stresses?

We identified that upon fusion syncytia do not act as simply an island of mononucleate cells with their junctions removed. Cell-cell junctions are replaced by novel supracellular-sized structures spanning the cell’s cross-sectional area and much larger than the size of a single, mononuclear cell: large-scale reorganization over vast distances leads to the formation of dense nuclear rings, large radial microtubule networks, and basal radial actin stress fibers. The supracellular structures we identified exist in our system for both isolated syncytia and syncytia within a tissue. Thus, the structures are not an artifact of increasing pressure.

### Supracellular structures participate in syncytial area maintenance

Our findings indicate that supracellular nuclear structures correlate with syncytial area and shape maintenance: nuclear aggregation evolves similarly to cell area, indicating that nuclear positioning may be important for how a syncytium retains cross-sectional area. While nuclear rings help syncytia resist compression relatively better than mononucleate cells, an even more efficient strategy for maintaining area for large syncytia may be nuclear repulsion. Large syncytia with the largest amount of aggregation lose more area than smaller syncytia that are able to keep their nuclei more relatively spread. Nuclear repulsion is seen, for example, in the drosophila blastoderm where nuclei are spread evenly across the entire syncytial cytoplasm (32). In this case, however, there is no compression from a second mononucleate population.

Drug inhibitions to identify the role of the cytoskeleton in holding up the cell size and shape highlighted the role of microtubules. When the microtubule network is destroyed, however, we see that the cells get larger rather than smaller. We interpret this result as giving insight into the interplay between the forces exerted by the syncytia and surrounding mononucleate cells. Previous experiments on isolated mononucleate MDCK cells have found that depolymerization of microtubules increases cell contractility, both because of upregulation of traction force pathways (33) and because microtubules are no longer providing resistance for those exerted forces. For our experiments, we similarly hypothesize that syncytia are exerting an outward force to resist compression by the crowding of their mononucleate neighbors. When the microtubule networks of those neighbors are removed, they lose some of the mononucleate tissue’s resistance to that outward force; the syncytia subsequently get larger because of this decreased resistance from their neighbors. We also find that syncytia maintain the same perimeter during inhibition, indicating that the increase in area is largely localized to expanding out the excess perimeter associated with the syncytial protrusions. Future studies to directly measure the traction forces of syncytia and mononucleates could directly interrogate this hypothesis.

In contrast to microtubule inhibition, we found that inhibiting filamentous actin has no effect on the size or shape of the syncytia. This suggests that while the magnitude of the forces between the mononucleate tissue and the syncytia might be reduced with the depolymerization of actin, the force balance is maintained. This result further indicates that the microtubules play a key role in maintaining the outer edges of the syncytia. However, since disrupting either actin or microtubules simultaneously resulted in changes in neighboring cell density and mechanics, more targeted approaches to selectively perturb only the syncytial cytoskeleton without disrupting mononucleate cells would be able to more quantitatively isolate the pressure syncytia exert.

### Syncytial persistence *in vivo*

The syncytia in our experiments are very rarely extruded. In some *in vivo* conditions, such as wound healing in the epicardium, the multinucleated cells are short-lived and are typically extruded from the tissue after gap closure (34). In other cases, such as in serious lung infections of Sars-CoV-2, syncytia can persist and live alongside healthy mononucleate cells for weeks to months (14). Why are some syncytia quickly removed while other syncytia remain within a healthy tissue for this extended amount of time? Our work indicates that for our system small syncytia – those with 2-9 nuclei – are best equipped to resist compressive pressure from the surrounding tissue. This could give insights into strategies that viruses may use to persist within a tissue. One possibility is that particular viruses have evolved to generate the degree of cell-cell fusion that achieves a context-optimal size of syncytia. Syncytial size could also be regulated by effects of the local environment, including selective host immune response or crowding. Previous work on syncytia triggered by HSV infections found an experimental size discrepancy: HSV-triggered fusion *in vitro* can form syncytia with hundreds or even thousands of nuclei, while *in vivo* measurements of lesions within patients typically contained fewer than 10 nuclei (11). Future work quantifying how cell size and internal reorganization influences the lifetime of *in vivo* syncytia would have implications for future treatments of viral-induced syncytia and other pathological multinucleated cells.

## Materials and Methods

### Cell culture

MDCK-SIAT-1 cells (Sigma-Aldrich, 05071502) stably expressing HA from influenza A/Aichi/2/1968 (X31) virus were generated using the Sleeping Beauty transposon system(35). Briefly, the X31 HA coding sequence was cloned into a Sleeping Beauty transposon plasmid containing a constitutive EF-1 promoter and a puromycin resistance gene. MDCK-SIAT-1 cells were thawed and passed once before transfection using the Neon NxT Electroporation System (Thermo Fisher Scientific) following the manufacturer’s protocol. Briefly, cells were trypsinized, washed twice with PBS, and resuspended in Neon Resuspension Buffer at 1 *×* 10^7^ cells/mL. For 10 µL electroporation, 1 *×* 10^5^ cells were transfected with 1.5 µg of the X31 HA Sleeping Beauty transposon plasmid together with 0.15 µg of the SB100 transposase plasmid.

Electroporation was performed as recommended by the manufacturer with a pulse voltage of 1650 V, a pulse width of 20 ms, and one pulse. Following electroporation, cells were immediately transferred to 6-well plates containing 2 mL of pre-warmed growth medium without selection.

At 48 h after transfection, the medium was replaced with selection medium (supplemented DMEM with 1 µg/ml puromycin). Puromycin-resistant cells were subsequently expanded while maintained under selection. Surface expression of X31 HA was validated by flow cytometry using conjugated HC19 anti-HA antibody(36), confirming HA expression in *>* 95% of cells.

The MDCK-SIAT-1 without HA modification (MDCK-WT) and MDCK-SIAT-1 with constitutive HA modification (MDCK-HA+) cells were cultured in DMEM supplemented with 10% FBS and 1% Penicillin-Streptomycin at 37C and 5% CO2. To maintain the HA modification, the MDCK-HA+ cells were treated with 1 µg/ml puromycin every other passage. Cells were routinely checked for mycoplasma with Hoechst staining and PCR testing.

Cells were seeded at 25% confluency in a 6 well cell culture dish with 96% MDCK-WT and 4% MDCK-HA+ cells. We selected 4% MDCK-HA+ seeding to create syncytia that are fully surrounded by mononucleate neighbors, and to optimize the number of syncytia per field of view. Before seeding, care was taken to fully pipette mix the MDCK-WT cells to form a roughly uniformly dense background of mononucleates. We mixed MDCK-HA+ cells less well by doing less pipette mixing, preserving some small aggregates during seeding to create some larger syncytia.

After 24 hours, we replaced the media with OptiMEM supplemented with 1 µg/mL TPCK-trypsin for 18 hours, which activates HA for fusion. To induce fusion, we treated cells with a sodium citrate buffer adjusted to pH=5 for 1 minute, rinsed twice with PBS, and returned the cells to OptiMEM. After 1 hour, we returned the cells to supplemented DMEM. For nuclear staining, we added 100 ng/mL Hoechst 33342 to culture media for 1 hour before imaging, followed by 2 PBS washes and a return to media.

### Imaging

Phase contrast imaging was performed using a Nikon Ti2 inverted microscope equipped with an OKO CO2 and temperature-controlled environmental enclosure maintained at 37 C and 5% CO2. Images were acquired using a Nikon Plan Fluor 10x/0.3 NA Ph1 DLL objective and captured using a Hamamatsu ORCA-Flash4.0 LT digital CMOS camera (model C11440), with a final pixel size of 1.5385 pixels per micron. For most experiments, images were collected every 15 minutes for 24 hours. We collected 176 fields of view across 18 wells of three biological replicates, recording 1,039 syncytia. For experiments with Hoechst-labeled nuclei, we collected 66 fields of view with 311 syncytia across one biological replicate. Those samples were also illuminated with 350 nm light from a Lumencor Sola Light Engine. For inhibition experiments, images were collected every 5 minutes for 2 hours. We collected 108 fields of view with 338 syncytia (164 control, 174 nocodazole treated) across three biological replicates for the nocodazole treatment experiments and 93 fields of view with 429 syncytia (171 control, 258 cytochalasin-D treated) across three biological replicates. For control experiments, cells are treated with an equivalent concentration of DMSO.

### Immunofluorescence

Immunofluorescent staining for actin was done on confluence tissue layers grown on glass bottom dishes, fixed with 4% paraformaldehyde for 15 minutes. The glass bottom of the dish was gently removed, and permeabilized with 0.1% Triton X100 for 10 minutes. The cells were then blocked with 1% BSA and 10% FBS in PBS for 1 hour. Cells were stained with a 1:400 dilution of phalloidin (Thermo Fisher, A12379) and mounted onto glass microscope slides using ProLong Diamond Antifade Mountant with DAPI (Thermo Fisher, P36966) and left to cure in the dark for 24 h at room temperature. In between steps, slides were washed with PBS with 0.2% Tween20. For staining microtubules, the cells were fixed with cold methanol for 3 minutes, permeabilized and blocked as above, and incubated in 1:200 alpha tubulin (DM1A) mouse monoclonal antibody (Thermo Fisher, 62204) overnight at 4C. Cells were then incubated in 1:500 donkey anti-mouse IgG labeled with Alexa Fluor 647 (Invitrogen, A31571) for 1 hour and mounted as above. Slides were imaged with a Nikon AX-R system mounted on a Ti2-E inverted microscope (Nikon Instruments) with a 60x oil immersion objective. Images of the orientation of microtubule and actin networks were generated using the OrientationJ plugin for FIJI.

### Cell boundary identification

Mononucleate cell boundaries were identified based on a custom trained model in Cellpose version 3.1.1.1 (37). The model was based on identification of cells using the live-cell-cp3, with manual correction to not identify any multinucleated syncytial cells. The new model was trained on 68 labeled images. Average mononucleate area change was calculated using the population-averaged cell area normalized by the population average at *t* = 0 for each field of view, and standard error on the mean of the change was calculated by considering the spread across these measurements.

Syncytial cell boundaries were identified using boundaries of the mononucleate cells, with human-in-the-loop adjustments. Masks were generated based on the non-labeled areas from cellpose identifications of the confluent tissue, and were marked as syncytial cells based on visual inspection. To account for random fluctuations of missing cell identification of mononucleates, the syncytia boundaries were calculated using a rolling average of the mononucleate cell labels of two frames before and after each frame of interest. The size and shape metrics of each cell were calculated using scikit-image measure functions. Perimeters were calculated using the scikit-image Crofton perimeter to minimize error due to intrinsic pixelation of the identified cell boundaries. We define small and large populations by fitting a Gaussian distribution to the peak of the distribution of syncytia areas at the initial time. To best fit to the shape of the peak in small sizes, we fit a Gaussian curve to the data less than *A* = 3800 µm^2^. Small syncytia are defined as existing ±2 standard deviations from the mean; large syncytia are larger than 2 standard deviations from the mean (SI Fig S2).

### Isolated syncytia

Isolated syncytia were generated by culturing MDCK-HA+ cells onto fibronectin-coated glass-bottom dishes at a roughly 20% confluency. Nuclei were stained prior to fusion, and fusion was induced 1 day after culturing. Syncytia were imaged every hour up to 48 hours post-fusion. After imaging, nuclei were segmented using StarDist2D (38–40), using the pretrained “Versatile” model, with a lowered probability threshold of 0.3 to account for dimming of nuclei over the timelapse. Syncytial nuclei were manually identified in the first frame, and were tracked using the OverLapTrack algorithm from the laptrack Python library, to isolate syncytial nuclei over the timelapse. For each frame, the nuclear convex hull was generated using the union of all syncytial nuclei masks. Because isolated syncytia have different initial sizes than syncytia in tissue, isolated syncytia are categorized as small and large depending on their number of nuclei. Based on a distribution of the number of nuclei for small and large syncytia in tissue (SI Fig S4), we define the cutoff to be *n* = 9.

### Curvature measurements

External contours were extracted from segmented cell masks and resampled uniformly along the cell’s arclength (SI Fig S9). Coordinates were smoothed using a periodic Gaussian kernel with a size-dependent width, 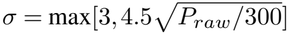 pixels, where *P_raw_* is the unsmoothed perimeter in pixels. First and second derivatives were evaluated using Gaussian-derivative kernels, and curvature was calculated as

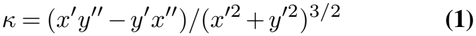

Positive curvature was assigned to outward-convex regions. Size-normalized curvature was defined as *z* = *κP/*(2*π*), using the smoothed-contour perimeter *P* rather than the Crofton perimeter. The standard deviation of *z* was calculated separately for each cell using arclength-weighted averages. Population curvature distributions gave each cell equal weight.

## Data availability

The data that support the findings of this article are not publicly available upon publication due to their large size, but are available from the authors upon reasonable request.

## ACKNOWLEDGEMENTS

Research reported in this publication was supported by the National Institute of General Medical Sciences of the National Institutes of Health under award number R00GM136915 and the Smith Family Foundation. It was also supported in part by the Intramural Research Program of the National Institutes of Health (NIH). The contributions of the NIH authors are considered Works of the United States Government. The findings and conclusions presented in this paper are those of the authors and do not necessarily reflect the view of the NIH or the U.S. Department of Health and Human Services. We thank Sophia Micale for early work developing protocols for cell fusion and Prof. Aparna Baskaran for helpful conversations. We also thank the Brandeis Light Microscopy Core Facility RRID: SCR025892 for equipment, and Dr. Andrew Stone for assistance. The transposon vector and a plasmid encoding the SB100 Sleeping Beauty transposase were generously provided by Dr. Jon Yewdell.

## Bibliography

1. Gautam Dey, Markus Ganter, and Marie Jacobovitz. Multinucleation as a recurring evolutionary strategy for scaling and plasticity. Current Biology, 36(10):R450–R463, May 2026. ISSN 0960-9822. doi: 10.1016/j.cub.2026.03.066.

2. Gidi Shemer and Benjamin Podbilewicz. Fusomorphogenesis: Cell fusion in organ formation. Developmental Dynamics, 218(1):30–51, 2000. doi: 10.1002/(SICI)1097-0177(200005)218:1<30::AID-DVDY4>3.0.CO;2-W.

3. Terry L. Orr-Weaver. When bigger is better: the role of polyploidy in organogenesis. Trends in Genetics, 31(6):307–315, June 2015. ISSN 0168-9525, 1362-4555. doi: 10.1016/j.tig.2015.03.011.

4. Céline Bruyère, Marie Versaevel, Danahe Mohammed, Laura Alaimo, Marine Luciano, Eléonore Vercruysse, and Sylvain Gabriele. Actomyosin contractility scales with myoblast elongation and enhances differentiation through YAP nuclear export. Scientific Reports, 9 (1):15565, October 2019. ISSN 2045-2322. doi: 10.1038/s41598-019-52129-1.

5. Berthold Huppertz and Martin Gauster. Trophoblast Fusion. In Thomas Dittmar and Kurt S. Zänker, editors, Cell Fusion in Health and Disease, pages 81–95. Springer Netherlands, Dordrecht, 2011. ISBN 978-94-007-0763-4. doi: 10.1007/978-94-007-0763-4_6.

6. Vicki P. Losick, Donald T. Fox, and Allan C. Spradling. Polyploidization and Cell Fusion Contribute to Wound Healing in the Adult Drosophila Epithelium. Current Biology, 23(22): 2224–2232, November 2013. ISSN 0960-9822. doi: 10.1016/j.cub.2013.09.029.

7. Yan Wang, Marco Antunes, Aimee E. Anderson, Julie L. Kadrmas, Antonio Jacinto, and Michael J. Galko. Integrin Adhesions Suppress Syncytium Formation in the Drosophila Larval Epidermis. Current Biology, 25(17):2215–2227, August 2015. ISSN 0960-9822. doi: 10.1016/j.cub.2015.07.031.

8. James S. White, Junmin Hua, Jasmine J. Su, Kaden J. Tro, Elizabeth M. Ruark, M. Shane Hutson, and Andrea Page-McCaw. Wound-Induced Syncytia Outpace Mononucleate Neighbors during Drosophila Wound Repair. eLife, 13, July 2026. doi: 10.7554/eLife.92593.2.

9. Ari S. Dehn, Levi Duhaime, Navdeep Gogna, Patsy M. Nishina, Kristina Kelley, and Vicki P. Losick. Epithelial mechanics are maintained by inhibiting cell fusion with age in Drosophila. Journal of Cell Science, 136(20):jcs260974, October 2023. ISSN 0021-9533. doi: 10.1242/jcs.260974.

10. Sarah Al-Maawi, Anna Orlowska, Robert Sader, C. James Kirkpatrick, and Shahram Ghanaati. In vivo cellular reactions to different biomaterials—Physiological and pathological aspects and their consequences. Seminars in Immunology, 29:49–61, February 2017. ISSN 1044-5323. doi: 10.1016/j.smim.2017.06.001.

11. Martin I. Muggeridge, Michael L. Grantham, and F. Brent Johnson. Identification of syncytial mutations in a clinical isolate of herpes simplex virus 2. Virology, 328(2):244–253, October 2004. ISSN 0042-6822. doi: 10.1016/j.virol.2004.07.027.

12. Benjamin Jessie and Hana M. Dobrovolny. The role of syncytia during viral infections. Journal of Theoretical Biology, 525:110749, September 2021. ISSN 0022-5193. doi: 10.1016/j.jtbi.2021.110749.

13. Julian Buchrieser, Jérémy Dufloo, Mathieu Hubert, Blandine Monel, Delphine Planas, Maaran Michael Rajah, Cyril Planchais, Françoise Porrot, Florence Guivel-Benhassine, Sylvie Van der Werf, Nicoletta Casartelli, Hugo Mouquet, Timothée Bruel, and Olivier Schwartz. Syncytia formation by SARS-CoV-2-infected cells. The EMBO Journal, 39(23): EMBJ2020106267, November 2020. ISSN 1460-2075. doi: 10.15252/embj.2020106267.

14. Oksana Palchevska and Francisco Dominguez. Syncytium: the viral escape room secret to persistent infection of SARS-CoV-2. Frontiers in Microbiology, 16, June 2025. ISSN 1664-302X. doi: 10.3389/fmicb.2025.1561274.

15. Julia Eckardt-Michel, Markus Lorek, Diane Baxmann, Thomas Grunwald, Günther M. Keil, and Gert Zimmer. The fusion protein of respiratory syncytial virus triggers p53-dependent apoptosis. Journal of Virology, 82(7):3236–3249, 2008. doi: 10.1128/jvi.01887-07.

16. Jasmine Moshiri, Ailsa R. Craven, Sara B. Mixon, Manuel R. Amieva, and Karla Kirkegaard. Mechanosensitive extrusion of Enterovirus A71-infected cells from colonic organoids. Nature Microbiology, 8(4):629–639, April 2023. ISSN 2058-5276. doi: 10.1038/s41564-023-01339-5.

17. Faith Fore, Dustin C. Bagley, Rocio Teresa Martinez-Nunez, Julia Aniscenko, Sebastian Johnston, and Jody Rosenblatt. Airway epithelia clear rhinovirus infection via two waves of cell extrusion. Science Advances, 12(39):eaef2562, 2026. doi: 10.1126/sciadv.aef2562.

18. Alberto Puliafito, Lars Hufnagel, Pierre Neveu, Sebastian Streichan, Alex Sigal, D. Kuchnir Fygenson, and Boris I. Shraiman. Collective and single cell behavior in epithelial contact inhibition. Proceedings of the National Academy of Sciences, 109(3):739–744, January 2012. doi: 10.1073/pnas.1007809109.

19. John Devany, Daniel M. Sussman, Takaki Yamamoto, M. Lisa Manning, and Margaret L. Gardel. Cell cycle–dependent active stress drives epithelia remodeling. Proceedings of the National Academy of Sciences, 118(10):e1917853118, March 2021. doi: 10.1073/pnas.1917853118.

20. John Devany, Martin J. Falk, Liam J. Holt, Arvind Murugan, and Margaret L. Gardel. Epithelial tissue confinement inhibits cell growth and leads to volume-reducing divisions. Developmental Cell, 58(16):1462–1476.e8, August 2023. ISSN 1534-5807. doi: 10.1016/j.devcel.2023.05.018.

21. Sangwoo Kim, Rana Amini, Shuo-Ting Yen, Petr Pospíšil, Arthur Boutillon, Ilker Ali Deniz, and Otger Campàs. A nuclear jamming transition in vertebrate organogenesis. Nature Materials, 23(11):1592–1599, November 2024. ISSN 1476-4660. doi: 10.1038/s41563-024-01972-3.

22. Valeriia Grudtsyna, Vinay S. Swaminathan, and Amin Doostmohammadi. Packing-driven mechanotransduction: local crowding overrides adhesion and stiffness cues for yap activation in cellular collectives. Journal of The Royal Society Interface, 22(233):20250490, 12 2025. ISSN 1742-5689. doi: 10.1098/rsif.2025.0490.

23. George T. Eisenhoffer, Patrick D. Loftus, Masaaki Yoshigi, Hideo Otsuna, Chi-Bin Chien, Paul A. Morcos, and Jody Rosenblatt. Crowding induces live cell extrusion to maintain homeostatic cell numbers in epithelia. Nature, 484(7395):546–549, April 2012. ISSN 1476-4687. doi: 10.1038/nature10999.

24. D. B. Staple, R. Farhadifar, J. C. Röper, B. Aigouy, S. Eaton, and F. Jülicher. Mechanics and remodelling of cell packings in epithelia. The European Physical Journal E, 33(2):117–127, October 2010. ISSN 1292-895X. doi: 10.1140/epje/i2010-10677-0.

25. Dapeng Bi, Xingbo Yang, M. Cristina Marchetti, and M. Lisa Manning. Motility-Driven Glass and Jamming Transitions in Biological Tissues. Physical Review X, 6(2):021011, April 2016. doi: 10.1103/PhysRevX.6.021011.

26. Alberto Puliafito, Luca Primo, and Antonio Celani. Cell-size distribution in epithelial tissue formation and homeostasis. Journal of the Royal Society Interface, 14(128):20170032, March 2017. ISSN 1742-5689. doi: 10.1098/rsif.2017.0032.

27. Héloïse Leroy, Mingyu Han, Marie Woottum, Lucie Bracq, Jérôme Bouchet, Maorong Xie, and Serge Benichou. Virus-Mediated Cell-Cell Fusion. International Journal of Molecular Sciences, 21(24):9644, January 2020. ISSN 1422-0067. doi: 10.3390/ijms21249644.

28. Yue Lu, Tezin Walji, Benjamin Ravaux, Pratima Pandey, Changsong Yang, Bing Li, Delgermaa Luvsanjav, Kevin H. Lam, Ruihui Zhang, Zhou Luo, Chuanli Zhou, Christa W. Habela, Scott B. Snapper, Rong Li, David J. Goldhamer, David W. Schmidtke, Duojia Pan, Tatyana M. Svitkina, and Elizabeth H. Chen. Spatiotemporal coordination of actin regulators generates invasive protrusions in cell–cell fusion. Nature Cell Biology, 26(11):1860–1877, November 2024. ISSN 1476-4679. doi: 10.1038/s41556-024-01541-5.

29. Sandra B. Lemke and Celeste M. Nelson. Dynamic changes in epithelial cell packing during tissue morphogenesis. Current Biology, 31(18):R1098–R1110, September 2021. ISSN 0960-9822. doi: 10.1016/j.cub.2021.07.078.

30. Andreas Schoenit, Siavash Monfared, Lucas Anger, Carine Rosse, Varun Venkatesh, Lakshmi Balasubramaniam, Elisabetta Marangoni, Philippe Chavrier, René-Marc Mège, Amin Doostmohammadi, and Benoit Ladoux. Force transmission is a master regulator of mechanical cell competition. Nature Materials, 24(6):966–976, June 2025. ISSN 1476-4660. doi: 10.1038/s41563-025-02150-9.

31. Praver Gupta, Sayantani Kayal, Nobuyuki Tanimura, Shilpa P. Pothapragada, Harish K. Senapati, Padmashree Devendran, Yasuyuki Fujita, Dapeng Bi, and Tamal Das. Mechanical imbalance between normal and transformed cells drives epithelial homeostasis through cell competition, June 2024. Pages: 2023.09.27.559723 Section: New Results.

32. Jorge de Carvalho, Sham Tlili, Lars Hufnagel, Timothy E. Saunders, and Ivo A. Telley. Aster repulsion drives short-ranged ordering in the Drosophila syncytial blastoderm. Development, 149(2):dev199997, January 2022. ISSN 0950-1991. doi: 10.1242/dev.199997.

33. Andrew Rape, Wei-hui Guo, and Yu-li Wang. Microtubule depolymerization induces traction force increase through two distinct pathways. Journal of Cell Science, 124(24):4233–4240, December 2011. ISSN 0021-9533. doi: 10.1242/jcs.090563.

34. Jingli Cao, Jinhu Wang, Christopher P. Jackman, Amanda H. Cox, Michael A. Trembley, Joseph J. Balowski, Ben D. Cox, Alessandro De Simone, Amy L. Dickson, Stefano Di Talia, Eric M. Small, Daniel P. Kiehart, Nenad Bursac, and Kenneth D. Poss. Tension Creates an Endoreplication Wavefront that Leads Regeneration of Epicardial Tissue. Developmental Cell, 42(6):600–615.e4, September 2017. ISSN 1534-5807. doi: 10.1016/j.devcel.2017.08.024.

35. Zoltán Ivics, Perry B Hackett, Ronald H Plasterk, and Zsuzsanna Izsvák. Molecular reconstruction of sleeping beauty, a tc1-like transposon from fish, and its transposition in human cells. Cell, 91(4):501–510, 1997. ISSN 0092-8674. doi: 10.1016/S0092-8674(00)80436-5.

36. James A. Williams, Long Gui, Nancy Hom, Alexander Mileant, and Kelly K. Lee. Dissection of epitope-specific mechanisms of neutralization of influenza virus by intact igg and fab fragments. Journal of Virology, 92(6):10.1128/jvi.02006–17, 2018. doi: 10.1128/jvi.02006-17.

37. Carsen Stringer, Tim Wang, Michalis Michaelos, and Marius Pachitariu. Cellpose: a generalist algorithm for cellular segmentation. Nature Methods, 18(1):100–106, January 2021. ISSN 1548-7105. doi: 10.1038/s41592-020-01018-x.

38. Uwe Schmidt, Martin Weigert, Coleman Broaddus, and Gene Myers. Cell detection with star-convex polygons. In Medical Image Computing and Computer Assisted Intervention - MICCAI 2018 - 21st International Conference, Granada, Spain, September 16-20, 2018, Proceedings, Part II, pages 265–273, 2018. doi: 10.1007/978-3-030-00934-2_30.

39. Martin Weigert, Uwe Schmidt, Robert Haase, Ko Sugawara, and Gene Myers. Star-convex polyhedra for 3d object detection and segmentation in microscopy. In The IEEE Winter Conference on Applications of Computer Vision (WACV), March2020. doi: 10.1109/WACV45572.2020.9093435.

40. Martin Weigert and Uwe Schmidt. Nuclei instance segmentation and classification in histopathology images with stardist. In The IEEE International Symposium on Biomedical Imaging Challenges (ISBIC), 2022. doi: 10.1109/ISBIC56247.2022.9854534.

