## Supplemental Materials for "Multinucleated cells resist crowding in an epithelial tissue"


#### Supplemental Movies

**Movie S1.** Representative time series of co-culture MDCK tissue with syncytia and mononucleate cells; nuclei are labeled with Hoechst 33342 (cyan). Identified boundaries of mononucleate cells and syncytia are shown colored by their area. Time step is 15 minutes, and image is 1331.2 µm × 1328.6 µm in size.

**Movie S2.** Representative time series of small and large MDCK syncytia showing nuclear aggregation; nuclei are labeled with Hoechst 33342 (cyan).

**Movie S3.** Representative time series of MDCK syncytia before and after inhibition experiments. Cells are treated with 0.5 µM Cytochalasin D and 5 µM nocodazole in the first and second half of the video, respectively.

### Supplemental Figures

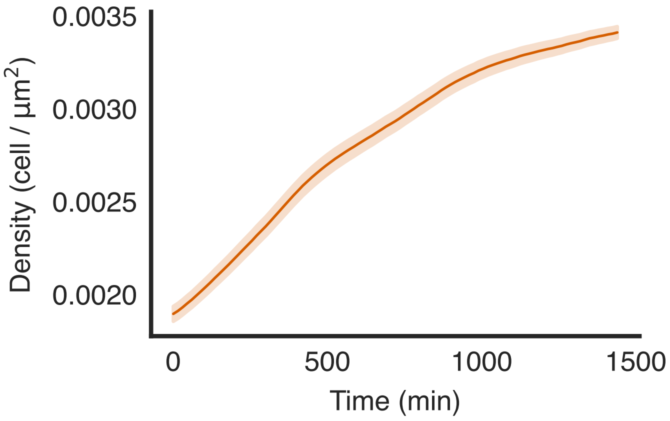


Figure S1: Mononucleate cell density increases over time due to cell proliferation. Dark line represents mean value of density; shaded regions represent standard error of the mean.

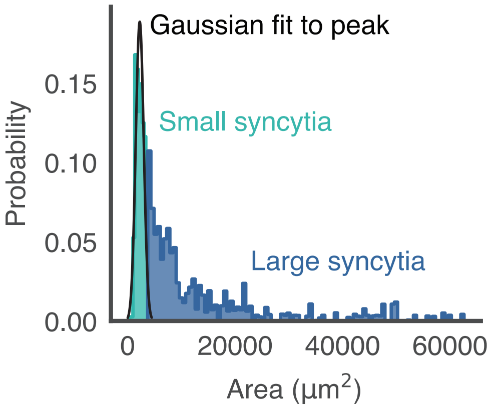


Figure S2: Distribution of initial areas of small and large syncytia post fusion. The Gaussian curve (black) defines the cutoff between populations. Small syncytia are defined as existing $\pm$ 2 standard deviations from the mean; large syncytia are larger than $2\sigma$ from the mean.

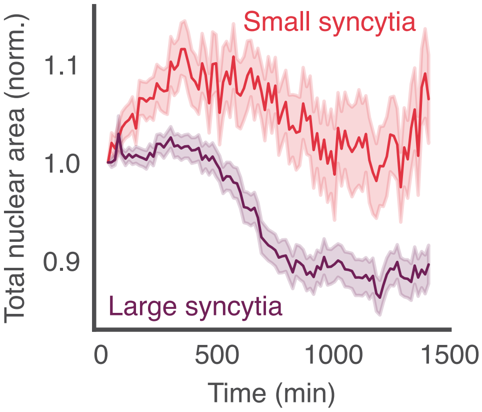


Figure S3: Total nuclear area over time (normalized). Small syncytia (red) have roughly constant total nuclear area over time, while large syncytia (purple) have a decrease in total nuclear area due to the increased density and overlap of the aggregated nuclei.

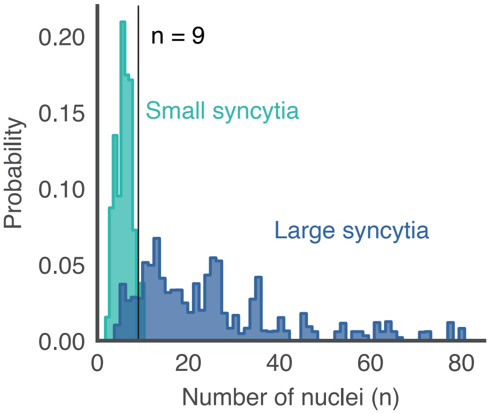


Figure S4: Distribution of number of nuclei identified in small and large syncytia, as defined by their initial cross-sectional area. Small syncytia largely have fewer than 9 nuclei (marked by black line). Large syncytia have a larger spread, but largely have more than 9 nuclei. We chose $n = 9$ as a cutoff between populations based on these distributions.

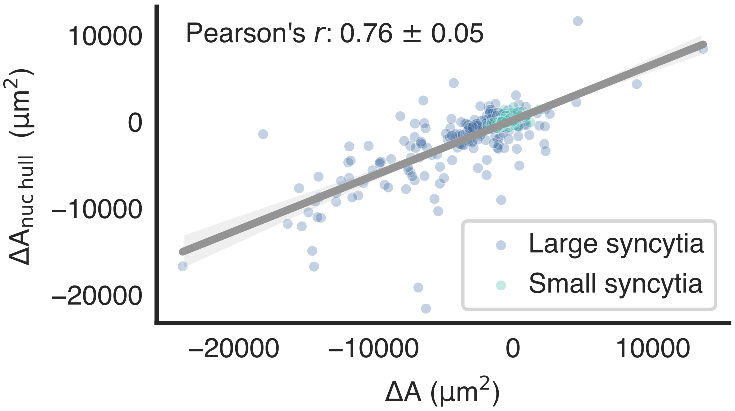


Figure S5: Correlation between change in cell area ($\Delta A$) and change in nuclear hull area ($\Delta A_{\text{nuc hull}}$), with linear regression plotted in gray, with 95% confidence intervals shown as shaded regions. The Pearson's correlation coefficient is $r = 0.76 \pm 0.05$, indicating a positive linear correlation.

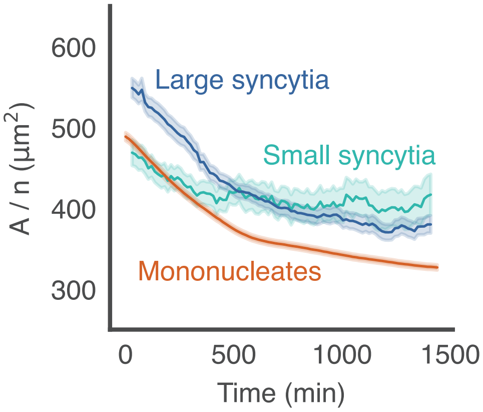


Figure S6: Area per nucleus ($A/n$) for small syncytia (teal), large syncytia (blue), and mononucleate cells (orange) over time. While large syncytia initialize with more area per nucleus than small syncytia, both end with approximately the same area per nucleus. The smaller relative drop in $A/n$ for small syncytia reflects that small syncytia maintain more cross-sectional area than large syncytia or mononucleates.

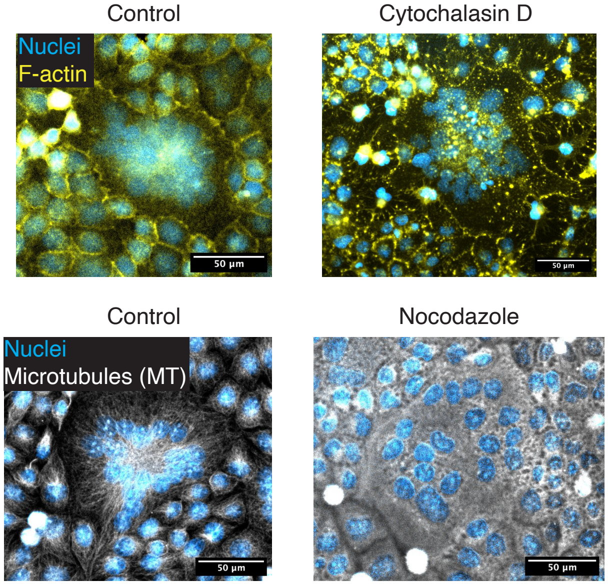


Figure S7: Immunofluorescent images of 4 different cells treated with DMSO and 0.5 µM Cytochalasin D (top row) and DMSO and 5 µM nocodazole (bottom row), fixed 40 minutes after treatment. Cells treated with inhibitors show breakdown of filamentous actin and microtubule structures, respectively.

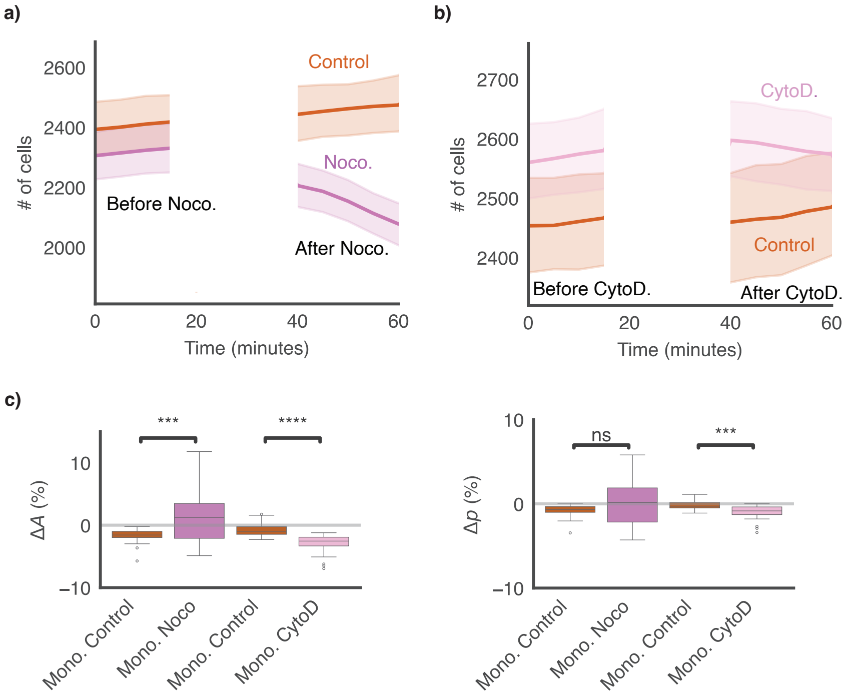



Figure S8: Number of mononucleates identified in tissues treated with 5 µM nocodazole (a) and 0.5 µM Cytochalasin D (b). Both inhibitors result in a decrease in cell number after treatment, as seen by the change in the value of slope from positive (before treatment; cells are proliferating) to negative (after treatment; cells exit tissue). (c)Change in area $A$ and perimeter $p$ of mononucleated cells in the presence of inhibitors. In control cases, mononucleate cells have the expected negative change in $A$ and $p$ as cells proliferate. In the presence of nocodazole, mononucleate cells do not have a clear increase or decrease in $A$ or $p$. In the presence of Cytochalasin D, mononucleate cells have an increased negative change in $A$ and $p$ as cells shrink and round.

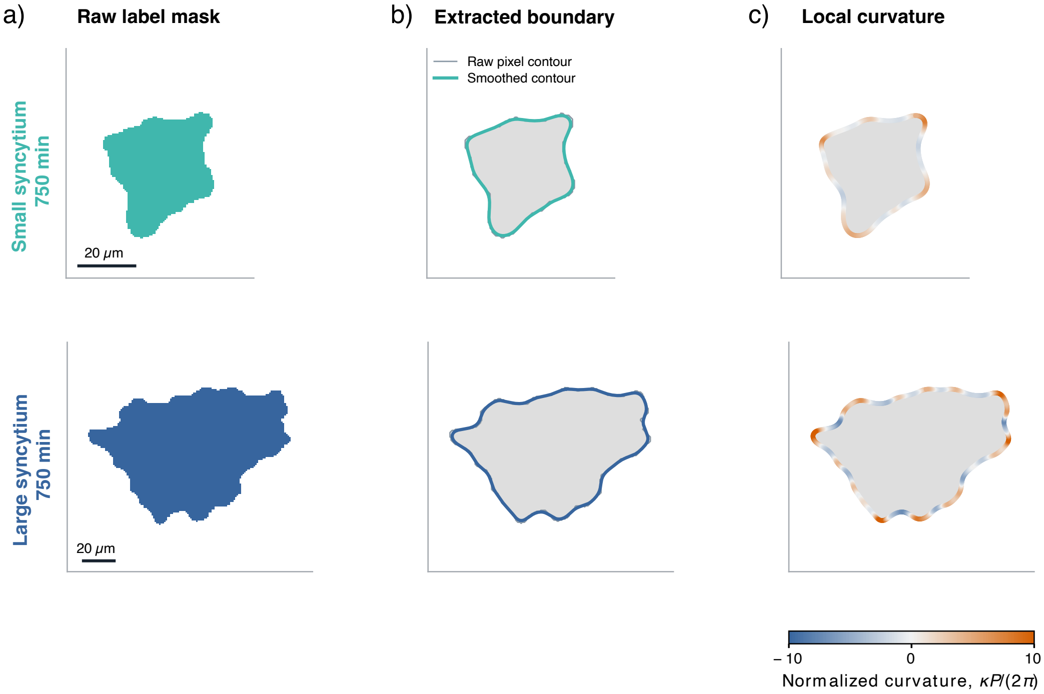


Figure S9: Boundary smoothing and curvature calculation for small and large syncytia. (A) Raw segmentation masks of a small (green) and large (dark blue) syncytium at 750 min. (B) Extracted pixel contours (gray) and smoothed outlines (population colors). Outlines were smoothed by averaging nearby boundary positions with a Gaussian filter that wraps continuously around the closed boundary. The smoothing width increased gradually with boundary length, with a minimum width to reduce pixel-scale irregularities. The same smoothing rule was used for both populations. (C) Smoothed outlines colored by normalized curvature, $\kappa P/(2\pi)$, where P is the smoothed perimeter. Positive curvature (red) indicates outward-convex regions; negative curvature (blue) indicates inward-concave regions.
